# When neighbours matter: colony size shapes age-specific reproductive trajectories in a facultatively colonial raptor

**DOI:** 10.64898/2026.12.08.772177

**Authors:** EP Badás, JM Aparicio

## Abstract

Many vertebrate species breed in close proximity to conspecifics. Colonial breeding may carry both fitness costs and benefits through behavioural and physiological processes such as information transfer, competition, parasitism or increased stress. However, whether the social environment influences fitness via age-dependent reproductive trajectories remains largely unexplored. Facultatively colonial species, which show marked variation in group size, offer a unique opportunity to address this. Using longitudinal data collected over 15 years, and separating within- from between-individual age effects, we evaluated age-related reproductive success across a colony-size gradient in a wild raptor, the lesser kestrel (*Falco naumanni*). We found strong evidence for selective disappearance in both sexes. Age-dependent reproductive performance varied with sex and colony size. In females, there was a non-linear change in laying date with age but not in reproductive success. In males, there was reduced fledging success at advanced ages when they bred in solitary or small colonies, whereas in medium-large colonies, reproductive success continued to improve with age. We suggest that colony size may shape the costs of ageing, potentially reflecting an optimal colony size. Our findings highlight the social environment as a potentially important and overlooked source of variation in ageing trajectories in wild populations.

## 1. Introduction

Social interactions shape individual life histories across animal taxa[1], with effects potentially starting before conception (via parental effects[2]), and spanning an individual’s entire lifetime. The benefits of sociality may range from sharing various types of information among conspecifics –including cues for protection from predators through collective vigilance and dilution effects [3], information on the location and quality of food resources[4], or cues about habitat quality and breeding-site suitability obtained from the reproductive performance of conspecifics[5]– to more complex behaviours such as cooperative breeding [6]. But sociality also entails costs. Gregarious individuals often experience greater stress due to social interactions or increased mate competition, which may result in reduced fitness, survival and longevity [7–9]. Group-living and engaging in social interactions may also increase pathogen exposure compared with solitary living [10]. Indeed, greater early-life exposure to pathogens within (larger) social groups can enhance later-life immunity in humans [11] and model species [12], but may simultaneously increase the risk of late-life auto-immunity. Indeed, in non-model species, developing in bigger social groups was related to faster age- and sex-specific declines in individual immune profiles [13], demonstrating the pervasive long-term consequences of the social environment. However, how social conditions contribute to fitness declines with age remains poorly understood in wild populations.

Reproductive senescence, or the progressive decline in reproductive success with age, has been widely acknowledged in wild populations[14]. Differences between individuals may arise in the onset and/or rate of reproductive senescence[15]. For example, factors such as early-life stress[16,17], increased reproductive effort[18,19] or being born to older parents[20–22] are known to accelerate senescence, though the pattern and pace of decline may vary greatly across individuals, even within the same species. One underexplored factor that may contribute to this substantial between-individual variation in ageing rates is the social environment. Although social effects on senescence have been documented across species along the sociality continuum [23] and, in some cases, within species, most studies have focused on cooperatively breeding systems. In particular, studies in cooperatively breeding birds suggest that more helpers in the social group can delay reproductive senescence [24]. By contrast, the role of the social environment in shaping senescence remains largely unexplored in facultatively colonial species, where some individuals may breed solitarily while others breed in colonies of varying sizes. Whether varying social contexts alter the relationship between age and reproductive success within a single species is largely unknown.

Here, we use long-term data on reproductive performance to explore longitudinal changes in age-specific breeding success in relation to social conditions in a wild population of lesser kestrel (*Falco naumanni*). The lesser kestrel is a small migratory raptor that reaches its breeding grounds in the Mediterranean region in late winter/early spring [25], whose breeding behaviour spans a natural gradient in the number of conspecifics surrounding their nesting sites, from solitary pairs to high-density colonies (more than 60 pairs in some cases) [26]. Moreover, kestrels are known to integrate social information from the colony when selecting breeding areas and benefit from lower predation risk in bigger colonies [27], providing a natural within-species system in which social effects on ageing trajectories may emerge. Thus, in this study we specifically test whether fledgling success: (i) changes with age, (ii) exhibits sex differences and (iii) is linked to group size. We hypothesize different within-individual patterns of decline in reproductive performance with age between sexes, as seen recently in other raptor species [28], and across group sizes. If the social environment shapes ageing costs, senescence rates may be lowest for individuals breeding in optimal-size colonies and increase towards either end of the sociality gradient. Alternatively, only solitary and small-colony breeders may exhibit accelerated reproductive senescence if larger social groups mitigate age-related fitness declines.

## 2. Methods

### (a) Study species and data collection

We conducted this study in central Spain (39°20’N, 3°15’W, 600-800 m a.s.l.) in the provinces of Toledo and Ciudad Real, on a lesser kestrel population that breeds in abandoned human constructions (mostly farmhouses) under tiled roofs and inside wall holes. The study area covers ∼1,000 km^2^ in a plain with pasture lands, olive and pine plantations and vineyards. From May onwards from 1991 to 2008, 51 lesser kestrel colonies in this area were routinely monitored every 6 days. Colony size was estimated as the sum of adult pairs that laid at least one egg. Data on the pair identity was obtained by capturing the breeding adults by hand in their nest during incubation, and they were assigned to each sex based on their sexually dimorphic plumage. Age of the adult pair was then either obtained exactly (when the individual was ringed as nestling and recruited into the population or observed via plumage characteristics as first year) or unknown (when via plumage characteristics, the individual was estimated as second year adult or older). However, for those individuals with unknown age a minimum age of 2 years old was assigned upon first capture and an age of (2 + number of elapsed) years old was assigned in subsequent years when they returned to breed in the population. Nestlings were ringed at 5-7 days old. Clutch size and number of fledglings (at 29-30 days old) were also recorded for each nest.

### (b) Statistical analyses

Statistical analyses were conducted in R version 4.5.3 (R Development Core Team 2019). Monitored breeding attempts ranged from 1 to 6 events and ages ranged from 1 to 9 years old (further details in Table S1, electronic supplementary material). To explore age and social environment effects on reproductive performance we used the proportion of fledglings out of the clutch size as dependent variable in Generalised Linear Mixed Models (GLMMs) with beta-binomial error distribution (selected over the binomial based on AICc) fitted in the glmmTMB 1.1-7 package [29] and zero-inflation correction, as revealed by residuals’ exploration in the DHARMa 0.4-7 package [30]. Models were run separately for each sex (N = 844 observations from 619 males; N =1023 from 737 female kestrels) to avoid model complexity with the addition of a three-way interaction and a random effect (nest identity). Including laying date as a fixed effect reduced sample size to 953 observations in females and 778 in males owing to missing values. As results led to identical conclusions (electronic supplementary material, Table S2), here, we present the models excluding laying date. Between and within-individual age effects were included as fixed effects separately, following within-individual centring [31], a method that allows to specifically identify presence / absence of reproductive senescence patterns. Briefly, between-individual (population-level) age effects were evaluated by including average age (μ age, averaged age over the sampling occasions for the focal individual) in its linear and quadratic terms because we expected non-linear variation associated with population age structure. The quadratic function provided a biologically relevant description of between-individual age effects while avoiding further model complexity. In contrast, the shape of the within-individual age trajectory was unknown a priori. Therefore, to avoid restricting it to a symmetric shape around its peak (quadratic) and allow flexible estimation of age-dependent changes in reproductive performance, within-individual age effects (δ age, the difference between age at sampling and μ age) were fitted using splines (3 degrees of freedom, hereafter df). Our interest in the spline component was specifically to evaluate the shape of within-individual ageing trajectories while average age was included primarily as a term to control for selective (dis)appearance.

For individuals of unknown age, we estimated age from individual-specific age intervals. The lower bound corresponded to the minimum known age based on observation history (see data collection above), whereas the upper bound was obtained using the BaFTA package function ‘CalcMinMaxAge’ [32] based on 9 years old being the maximum known age in our kestrel population. Estimated age was calculated as the arithmetic mean between those bounds. Our approach assumes that the true age lies within the biologically plausible age range identified for each individual providing a single-point estimate while retaining information from both lower and upper age bounds. To evaluate the influence of our estimated age on model inference, models were also run in the subset of individuals of exact known age (electronic supplementary material, Table S3), yielding qualitatively similar results. Note that we also run analogous models on fledgling number, which yielded qualitatively identical results. However, because fledgling number models fitted to the known-age subset showed poorer residual diagnostics, we present the models on the proportion fledged in the main text.

Colony size was categorised based on the observed distribution of breeding group sizes in the monitored colonies and included as fixed effect in interaction with the splines δ age term. Initial classifications based on colony-size quantiles produced up to five categories, but these were subsequently merged to ensure adequate sample sizes and statistical power within each class. Colonies were therefore classified as small (≤ 12 breeding pairs, including solitary breeders), medium-large (13-42 breeding pairs), and very large (> 42 breeding pairs). These categories broadly capture biologically distinct social environments while accommodating the highly skewed distribution of colony sizes in the study population. Because the costs and benefits of colonial breeding are not expected to vary linearly with group size, analyses were only conducted using the categorical (and not continuous) classification to identify potential threshold responses and qualitatively distinct social environments that may influence age-dependent reproductive trajectories.

Similarly, in female lesser kestrels, we explored age and social environment effects on laying date by building a Gaussian GLMM model with identity link, and included μ age and its quadratic term, and δ age and its splines terms in interaction with colony size category as fixed effects. All three GLMM models included colony ID, breeding year and individual ID as random effects.

## 3. Results

In both male and female lesser kestrels, reproductive success showed a strong non-linear relationship with average age (Table 1, Fig. 1), with highest fledgling success in the population in individuals whose μ observed age was 4.6 years old of in females and 4.5 years old in males. This indicated a strong age structure in the population, because individuals reaching higher μ observed age showed lowest fledgling success: in other words, good-quality breeders disappeared from the population. The zero-inflated component of both models revealed that breeding failures were significantly less frequent in very large colonies (Table 1). The estimated probability of complete failure decreased from 28% in solitary / small colonies to 16% in very large colonies for females (Table 1, intercept = -0.9227 and β_large colonies_ = -0.7478), and from 28% to 13% for males (Table 1, intercept = -0.9271 and β_large colonies_= -0.9681), corresponding to reductions in failure odds of 53% and 62%, respectively. Laying dates were earliest at a female average age of approximately 4 years in the population (β_μ age_ = -0.45564, 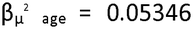, Table 1). Within-individuals, laying date exhibited a U-shaped relationship with age (Table 1, Fig. 2a), with females progressively advancing breeding from youth to middle age (approximately 12 days earlier on average), before breeding later again at older ages (5-6 days later on average). We found no evidence that within-individual age trajectories differed among colony-size categories in females (Table 1). In contrast, males exhibited a colony-specific age trajectory, with significant interactions between colony-size category and within-individual age spline terms 2 and 3 (Table 1): the age-related reproductive performance pattern in medium-large colonies varied significantly from the age-related pattern seen in small colonies / individuals breeding in solitary (Fig. 2b). In the latter, individuals showed a typical hump-shaped relationship consistent with reproductive senescence (reproductive success declined with age), while individuals breeding in medium-large colonies showed increased reproductive performance with increasing age and no decline. Individuals breeding in the largest colonies did not differ in there age-related reproductive performance pattern from the pattern found in small colonies / individuals breeding in solitary (Table 1, Fig. 2b).

**Table 1.** Parameter estimates from the generalised linear mixed models on the effect of age and colony size on fledgling success (in males and females), and on laying date in female lesser kestrels (females). The dependent variable is indicated in the top row for each model. The reference level for colony size is solitary / small colony size and the comparison level for each estimate is indicated in brackets. Variable names, β estimates (log-odds ratios from the logistic regression for the fledgling success models), statistic (Z) and P – value (P) are in bold when significant. Key: SE = standard error, Z = Z-statistic, P = Wald p-value, σ^2^ = residual variance, τ = variance, ICC = interclass correlation coefficient, δ age = within-individual effects, μ age = between-individual effects.

|  | **Fledgling success models** |  |  |  |  |  |  |  | **Laying date model** |  |  |  |
|  | **Males** |  |  |  | **Females** |  |  |  | **Females** |  |  |  |
| *Predictors* | β | *SE* | *Z* | *P* | β | *SE* | *Z* | *P* | β | *SE* | *Z* | *P* |
|---|---|---|---|---|---|---|---|---|---|---|---|---|
| (Intercept) | 0.75 | 1.36 | 0.55 | 0.582 | 0.36 | 0.88 | 0.41 | 0.684 | 1.75 | 0.48 | 3.62 | **<0.001** |
| **μ age** | **0.63** | **0.20** | **3.09** | **0.002** | **0.55** | **0.19** | **2.91** | **0.004** | **-0.46** | **0.10** | **-4.75** | **<0.001** |
| **μ age<sup>2</sup>** | **-0.07** | **0.03** | **-2.64** | **0.008** | **-0.06** | **0.02** | **-2.46** | **0.014** | **0.05** | **0.01** | **4.15** | **<0.001** |
| Colony size [Medium-large] | -2.79 | 1.62 | -1.72 | 0.085 | -0.73 | 1.85 | -0.39 | 0.695 | -0.53 | 0.73 | -0.73 | 0.468 |
| Colony size [Very large] | -4.00 | 3.22 | -1.24 | 0.213 | -0.67 | 2.18 | -0.31 | 0.758 | -1.73 | 1.18 | -1.46 | 0.143 |
| **δ age [1st degree]** | -0.11 | 0.67 | -0.16 | 0.873 | -0.10 | 0.53 | -0.19 | 0.847 | **-0.87** | **0.24** | **-3.54** | **<0.001** |
| **δ age [2nd degree]** | -3.70 | 2.70 | -1.37 | 0.170 | -1.61 | 1.66 | -0.97 | 0.334 | **-1.89** | **0.86** | **-2.19** | **0.028** |
| δ age [3rd degree] | -2.26 | 1.27 | -1.77 | 0.076 | -0.34 | 0.90 | -0.38 | 0.701 | -0.17 | 0.38 | -0.46 | 0.648 |
| Colony size [Medium-large] × δ age [1st degree] | 0.16 | 0.83 | 0.19 | 0.849 | -0.03 | 0.86 | -0.04 | 0.968 | 0.52 | 0.34 | 1.53 | 0.127 |
| Colony size [Very large] × δ age [1st degree] | 0.61 | 1.39 | 0.44 | 0.661 | -0.50 | 0.99 | -0.51 | 0.611 | 0.74 | 0.53 | 1.39 | 0.164 |
| **Colony size [Medium-large] × δ age [2nd degree]** | **6.90** | **3.50** | **1.97** | **0.049** | 1.35 | 3.99 | 0.34 | 0.735 | 1.10 | 1.58 | 0.70 | 0.486 |
| Colony size [Very large] × δ age [2nd degree] | 7.99 | 6.68 | 1.19 | 0.232 | 1.53 | 4.64 | 0.33 | 0.741 | 3.30 | 2.44 | 1.35 | 0.177 |
| **Colony size [Medium-large] × δ age [3rd degree]** | **4.65** | **1.81** | **2.57** | **0.010** | 1.04 | 1.72 | 0.60 | 0.546 | 0.29 | 0.73 | 0.39 | 0.694 |
| Colony size [Very large] × δ age [3rd degree] | 2.38 | 2.47 | 0.96 | 0.336 | 1.18 | 1.75 | 0.67 | 0.501 | 0.37 | 0.86 | 0.43 | 0.668 |
| **Zero-Inflated Model** |  |  |  |  |  |  |  |  |  |  |  |  |
| (Intercept) | -0.93 | 0.16 | -5.91 | **<0.001** | -0.92 | 0.14 | -6.77 | **<0.001** |  |  |  |  |
| Colony size [Medium-large] | -0.31 | 0.21 | -1.45 | 0.147 | -0.11 | 0.18 | -0.60 | 0.548 |  |  |  |  |
| Colony size [Very large] | -0.97 | 0.31 | -3.15 | **0.002** | -0.75 | 0.27 | -2.76 | **0.006** |  |  |  |  |
| **Random Effects** |  |  |  |  |  |  |  |  |  |  |  |  |
| σ<sup>2</sup> | 4.95 |  |  |  | 5.92 |  |  |  | 0.31 |  |  |  |
| τ<sub>individual ID</sub> | 0.00 |  |  |  | 0.00 |  |  |  | 0.11 |  |  |  |
| τ<sub>year</sub> | 0.32 |  |  |  | 0.31 |  |  |  | 0.43 |  |  |  |
| τ<sub>colony ID</sub> | 0.28 |  |  |  | 0.16 |  |  |  | 0.02 |  |  |  |
| ICC | 0.11 |  |  |  | 0.07 |  |  |  | 0.64 |  |  |  |
| N<sub>individual ID</sub> | 619 |  |  |  | 737 |  |  |  | 718 |  |  |  |
| N<sub>year</sub> | 15 |  |  |  | 15 |  |  |  | 15 |  |  |  |
| N<sub>colony ID</sub> | 39 |  |  |  | 39 |  |  |  | 38 |  |  |  |
| Observations | 844 |  |  |  | 1023 |  |  |  | 1004 |  |  |  |
| Marginal R<sup>2</sup> / Conditional R<sup>2</sup> | 0.018 / 0.123 |  |  |  | 0.011 / 0.084 |  |  |  | 0.031 / 0.654 |  |  |  |

**Figure 1.**
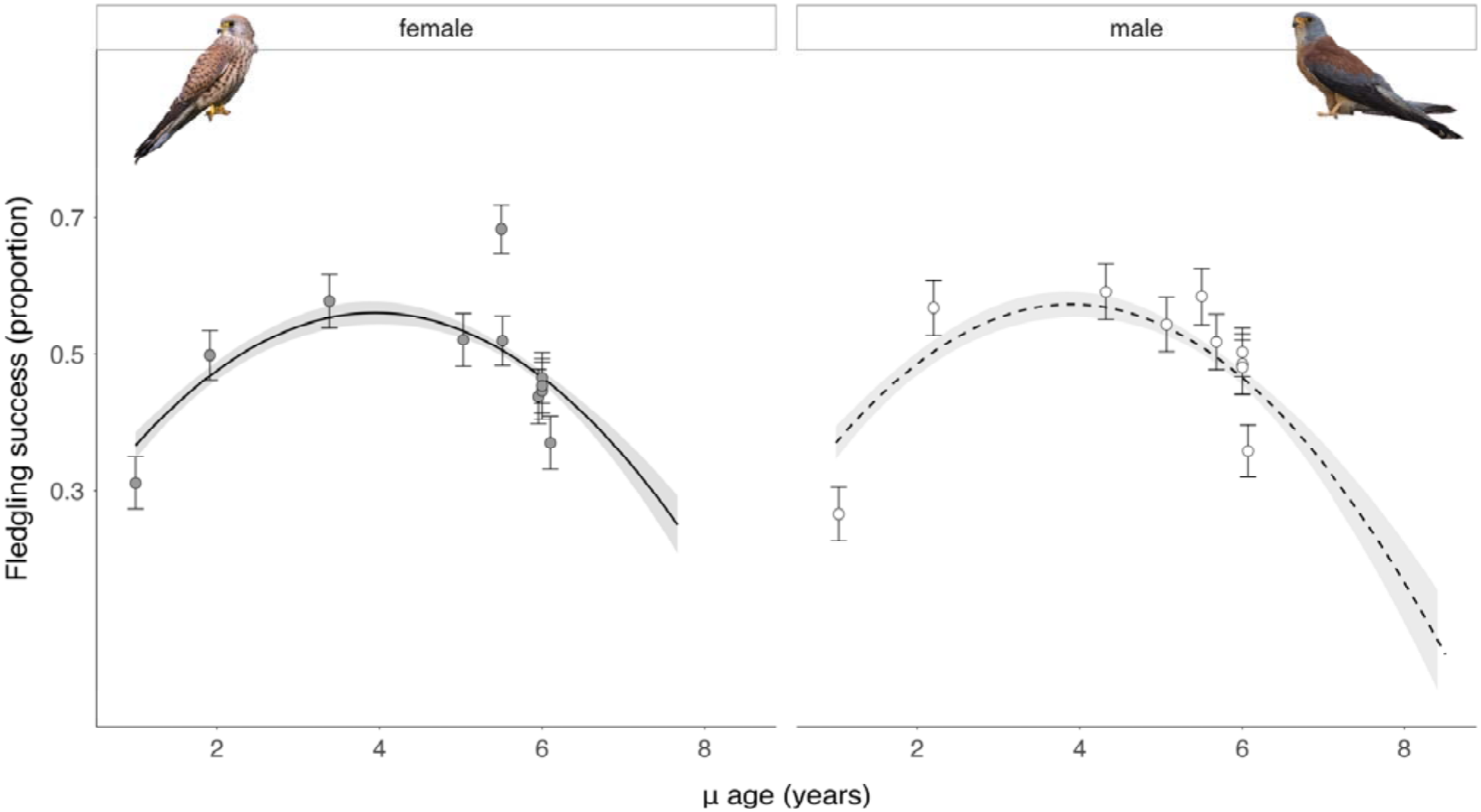
Fledgling success (proportion: no. of fledglings / clutch size) in relation to age in female (left) and male (right) lesser kestrels. Note that μ age represents between-individual (population level) effects and therefore does not reach maximum lifespan. Regression smoothed lines were extracted from the models in Table 1, with shaded areas representing 95% confidence intervals. Raw fledgling success proportion is shown as circles, averaged across age bins (grey = females, n=737; white = males, n=619). Bird illustrations adapted from Wikimedia Commons (CC BY-SA 4.0).

**Figure 2.**
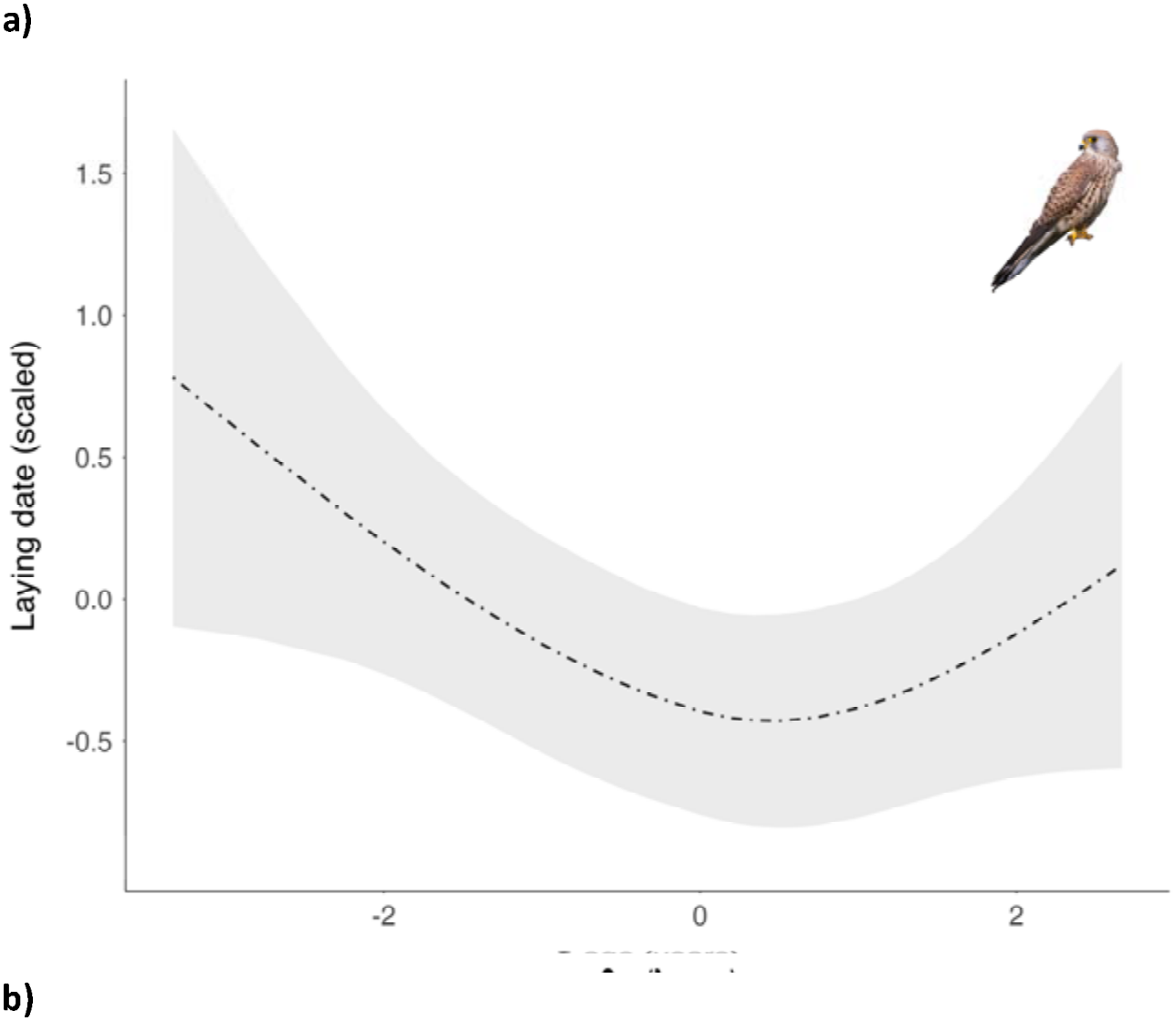
a) Predicted laying date in relation to age in female lesser kestrels. b) Predicted proportion of fledgling success (no. of fledglings / clutch size) in relation to age and colony size in male lesser kestrels (solitary and small-size colonies: left panel, medium-large colonies: middle panel, very large colonies: right panel). Regression smoothed lines represent the mean within-individual age effects (δ age, centred) and were extracted from the models in Table 1, with shaded areas as 95% confidence intervals. Bird illustrations adapted from Wikimedia Commons (CC BY-SA 4.0).

## 4. Discussion

In lesser kestrels, we found marked population heterogeneity in individual quality consistent with a selective disappearance pattern, which is an important confounding factor for senescence in wild populations. Interestingly, we found evidence that age-related reproductive trajectories differed among colony-size categories in males, with patterns consistent with reproductive senescence in solitary and small-colony breeders. This suggests that colony size, and thus the social environment, may influence age-related reproductive performance.

Our results revealed strong non-linear between-individual age effects on reproductive success consistent with a marked age structure in the population. Fledging success increased with mean kestrel age up to approximately 4.5 years and subsequently declined. Similar patterns have recently been documented in several long-lived species, including raptors, where selective appearance and disappearance can strongly influence apparent age-dependent reproductive performance [28]. However, the study in Eleonora falcons found selective appearance of good quality breeders, while here, we found that, on average, older lesser kestrels showed lower fledgling success. Individuals that were monitored for longer –and thus reached older ages in the population– were less successful breeders, as seen by the significant quadratic relationship between average age and fledgling success. Whether this pattern reflects reproductive senescence, age-related declines in other aspects of individual quality, or associated ageing costs remains uncertain. Future work should therefore determine whether age-related increases in reproductive effort are associated with reduced survival prospects in this species, potentially contributing to the observed age structure.

We also found that complete clutch failure was related to colony size, occurring significantly more often in females breeding solitarily or in small-size groups. Higher predation risk has previously been associated with complete breeding failure in Iberian lesser kestrel populations [33]. The lower probability of complete failure observed in very large colonies is therefore consistent with the antipredator benefits of colonial breeding, whereby increased vigilance and predator dilution reduce the likelihood of breeding failure [3,27]. We also found that females lay progressively earlier as they age before reaching a tipping point at which breeding becomes delayed again, a pattern that is consistent with early-life improvement followed by senescence-related deterioration in breeding phenology, but it was unrelated to colony size differences.

In fact, our results provide evidence that the social conditions can have sex-specific effects on the way reproductive performance changes with age within-individuals, in agreement with previous wild senescence studies in birds [28,34–36] and mammals [37]. The fact that colony-specific age trajectories only emerged in males suggests that the costs and benefits of sociality may differ between sexes. One possibility is that ageing males are less able to compensate for physiological costs associated with sexually selected traits. For example, melanin-based coloration in male kestrels has been linked to physiological and immunological trade-offs [38], potentially increasing vulnerability to age-related declines in performance. Indeed, sex differences in immune responses have been widely documented in vertebrates[39,40]. Females could be less susceptible to social stress than males due to testosterone having an immune-suppressive effect [41] and may thus be better able to compensate for the detrimental effects of group-living (social stress), as suggested in wild badgers [42]. Our results could point towards the male’s older age exerting a bigger effect on the pair’s reproductive success when breeding in solitary or in small colonies, but to date, these hypotheses remain speculative and should be further explored with further longitudinal and physiological data on both sexes.

Our results showed that within-individual reproductive senescence was limited and detected only in males, where age trajectories varied among colony environments. This indicates that the social conditions may influence how ageing is expressed, potentially generating solitary breeding and high-density colony-specific costs of reproduction that become apparent only later in life. An alternative explanation for the observed colony-specific age trajectory is that colony size reflects underlying differences in habitat quality rather than social processes per se. If medium-large colonies are located in higher-quality environments, age-related reproductive patterns could differ among colony sizes even in the absence of direct social effects. However, previous work in our study system suggests that food availability explains little of the variation in colony size [43,44], making resource-driven habitat heterogeneity an unlikely explanation for the patterns observed here. By contrast, habitat quality mediated through predation risk could generate similar patterns. Larger colonies experience lower predation risk in lesser kestrels [27], and differential dispersal following complete breeding failure may alter the age structure of colonies. Such non-random redistribution of individuals among colony sizes could contribute to the age-dependent reproductive trajectories detected in our analyses. Future studies should therefore investigate the relative roles of social interactions, predation risk and dispersal processes in shaping age-related reproductive performance.

Finally, in the female dataset, analyses restricted to individuals of known age yielded qualitatively similar age-related patterns to those obtained from the full dataset. In particular, the positive linear and negative quadratic effects of average age were recovered in both analyses, while evidence for colony-specific age trajectories remained weak, likely reflecting the reduced number of observations and repeated measures available in the exact known-age subset (213 versus 844 observations). These findings indicate that our main conclusions were not driven solely by the inclusion of estimated-age individuals and support the use of biologically constrained age estimates to increase sample size and statistical power in both sexes. Incorporating estimated-age individuals substantially increased sample size and allowed us to detect stronger within-individual variation in age trajectories with group size in females and a trend in males. Nevertheless, because estimated ages represent plausible rather than exact ages, our colony-specific age trajectories should be interpreted cautiously and would benefit from confirmation using additional longitudinal data.

Our results suggest that the social environment may influence age-dependent reproductive performance, with ageing costs for solitary breeders and individuals breeding in small and high-density groups. Future studies should shed more light on the within-individual reproductive senescence pattern in facultatively colonial species to unravel how social effects shape ageing rates.

## Ethics

Fieldwork was approved by the local Spanish authorities, the Environmental Agency of Comunidad de Castilla-La Mancha (JCCM) and the Ringing Office of the Ministry of Environment, who provided the necessary permits and licenses to ring and capture kestrels before conducting research.

## Data accessibility

Data and code used for this manuscript will be available upon acceptance, in Zenodo, digital repository with DOI.

## Author contributions

The study was conceived by EPB; Fieldwork was conducted by JMA; Statistical analyses were conducted by EPB; The paper was written by E.P.B. with comments from JMA.

## Acknowledgements

We thank J.L. Hernández, G. Pérez, R. Bonal, A. Muñoz, J. Ortego, G. Calbuig and P.J Cordero, who contributed to fieldwork.

