## Supplementary material for "When neighbours matter: colony size shapes age-specific reproductive trajectories in a facultatively colonial raptor"

**Electronic supplementary material for:**

Elisa P. Badás & José M. Aparicio

**Table of Contents:**

| **Supplementary tables** | Pages 2 - 6 |
| --- | --- |

**Table S1.** Sample sizes (number of observations) for each age class and number of breeding attempts monitored in lesser kestrels in this study. Rows refer to the full dataset (including individuals for which age was estimated) and the subset from those that only includes individuals with exact known age.

|  | **Breeding attempts**  **(sampling occasions)** | **1** | **2** | **3** | **4** | **5** | **6** | **-** | **-** | **-** |
| --- | --- | --- | --- | --- | --- | --- | --- | --- | --- | --- |
| Females | Full dataset | 581 | 132 | 52 | 19 | 4 | 1 | *-* | *-* | *-* |
|  | Exact known age subset | 150 | 36 | 16 | 7 | 2 | - | *-* | *-* | *-* |
| Males | Full dataset | 477 | 113 | 42 | 10 | 2 | 1 | *-* | *-* | *-* |
|  | Exact known age subset | 127 | 31 | 7 | 4 | - | - | *-* | *-* | *-* |
|  | **Age (in years)** | **1** | **2** | **3** | **4** | **5** | **6** | **7** | **8** | **9** |
| Females | Full dataset | 164 | 65 | 43 | 91 | 122 | 578 | 31 | 8 | 1 |
|  | Exact known age subset | 164 | 64 | 41 | 20 | 7 | 7 | 3 | 1 | 1 |
| Males | Full dataset | 106 | 54 | 33 | 88 | 107 | 465 | 19 | 12 | 1 |
|  | Exact known age subset | 106 | 53 | 31 | 25 | 7 | 1 | 1 | 1 | 1 |

**Table S2:** Parameter estimates from a generalized linear mixed model with beta-binomial error distribution on the effect of age and colony size on fledgling success in lesser kestrels. Note that this model includes laying date as fixed effect (as opposed to the one in the main text). The reference level for colony size is solitary / small colony size and the comparison level for each parameter estimate is indicated in brackets. Variable names, parameter estimates (β represent the log-odds ratios extracted from the logistic regression model), statistic (Z) and P – value (P) are in bold when significant. Key: SE = standard error, Z = Z-statistic, P = Wald p-value, σ^2^ = residual variance, τ = variance, ICC = interclass correlation coefficient, δ age = within-individual effects, μ age = between-individual effects.

|  | **Males Females** | | | | | | | |
| --- | --- | --- | --- | --- | --- | --- | --- | --- |
| *Predictors* | β *SE Z P* β *SE Z P* | | | | | | | |
| (Intercept) | 3.37 | 1.71 | 1.97 | **0.049** | 3.91 | 1.49 | 2.63 | **0.008** |
| **Laying date** | **-0.02** | **0.01** | **-2.55** | **0.011** | **-0.02** | **0.01** | **-3.47** | **0.001** |
| **μ age** | **0.53** | **0.20** | **2.62** | **0.009** | **0.46** | **0.19** | **2.41** | **0.016** |
| **μ age^2^** | **-0.06** | **0.03** | **-2.25** | **0.024** | **-0.05** | **0.03** | **-2.10** | **0.035** |
| Colony size [Medium-large] | -2.75 | 1.58 | -1.74 | 0.081 | -1.17 | 2.02 | -0.58 | 0.563 |
| Colony size [Very large] | -3.13 | 3.17 | -0.99 | 0.324 | -1.74 | 2.31 | -0.75 | 0.453 |
| δ age [1st degree] | -0.27 | 0.66 | -0.41 | 0.682 | -0.35 | 0.60 | -0.58 | 0.560 |
| δ age [2nd degree] | -3.54 | 2.62 | -1.35 | 0.177 | -2.19 | 2.13 | -1.03 | 0.304 |
| δ age [3rd degree] | -2.15 | 1.19 | -1.81 | 0.071 | -0.42 | 0.97 | -0.43 | 0.664 |
| Colony size [Medium-large] × δ age [1st degree] | 0.09 | 0.82 | 0.11 | 0.910 | 0.14 | 0.91 | 0.15 | 0.879 |
| Colony size [Very large] × δ age [1st degree] | 0.62 | 1.36 | 0.46 | 0.649 | 0.03 | 1.05 | 0.03 | 0.977 |
| **Colony size [Medium-large] × δ age [2nd degree]** | **7.33** | **3.41** | **2.15** | **0.032** | 2.63 | 4.31 | 0.61 | 0.542 |
| **Colony size [Very large] × δ age [2nd degree]** | **5.85** | **6.60** | **0.89** | **0.376** | 3.61 | 4.88 | 0.74 | 0.459 |
| **Colony size [Medium-large] × δ age [3rd degree]** | **4.70** | **1.75** | **2.68** | **0.007** | 1.35 | 1.79 | 0.75 | 0.451 |
| Colony size [Very large] × δ age [3rd degree] | 1.08 | 2.47 | 0.44 | 0.663 | 1.66 | 1.79 | 0.92 | 0.356 |

| **Zero-Inflated Model** | | | | | | | | |
| --- | --- | --- | --- | --- | --- | --- | --- | --- |
| (Intercept) | -1.24 | 0.18 | -6.79 | **<0.001** | -1.21 | 0.16 | -7.64 | **<0.001** |
| Colony size [Medium-large] | -0.08 | 0.23 | -0.36 | 0.720 | 0.04 | 0.20 | 0.20 | 0.842 |
| **Colony size [Very large]** | **-0.83** | **0.35** | **-2.39** | **0.017** | **-0.57** | **0.29** | **-1.95** | **0.051** |

| **Random Effects** | | |
| --- | --- | --- |
| σ^2^ | 5.46 | 6.25 |
| τ _individual ID_ | 0.00 | 0.00 |
| τ _year_ | 0.42 | 0.42 |
| τ _colony ID_ | 0.11 | 0.07 |
| ICC | 0.09 | 0.07 |
| N _individual ID_ | 570 | 687 |
| N _year_ | 15 | 15 |
| N _colony ID_ | 37 | 37 |
| Observations | 778 | 953 |
| Marginal R^2^ / Conditional R^2^ | 0.021 / 0.107 | 0.016 / 0.088 |

**Table S3:** Parameter estimates from a generalized linear mixed model with beta-binomial error distribution on the effect of age and colony size on fledgling success in lesser kestrels. Note that this model was run on individuals of known exact age only (N = 213 observations, 160 males; N = 272 observations, 186 females). The reference level for colony size is solitary / small colony size and the comparison level for each parameter estimate is indicated in brackets. Variable names, parameter estimates (β represent the log-odds ratios extracted from the logistic regression model), statistic (Z) and P – value (P) are in bold when significant. Key: SE = standard error, Z = Z-statistic, P = Wald p-value, σ^2^ = residual variance, τ = variance, ICC = interclass correlation coefficient, δ age = within-individual effects, μ age = between-individual effects.

|  | **Males Females** | | | | | | | |
| --- | --- | --- | --- | --- | --- | --- | --- | --- |
| *Predictors* | β *SE Z P* β *SE Z P* | | | | | | | |
| (Intercept) | -1.64 | 1.23 | -1.33 | 0.184 | -1.51 | 1.16 | -1.31 | 0.191 |
| **μ age** | **0.90** | **0.29** | **3.12** | **0.002** | **1.06** | **0.27** | **3.89** | **<0.001** |
| **μ age^2^** | **-0.10** | **0.04** | **-2.56** | **0.011** | **-0.12** | **0.04** | **-3.19** | **0.001** |
| Colony size [Medium-large] | 0.67 | 1.48 | 0.45 | 0.652 | **-6.65** | **3.93** | **-1.69** | **0.091** |
| Colony size [Very large] | 1.67 | 3.75 | 0.45 | 0.656 | 1.59 | 4.82 | 0.33 | 0.742 |
| δ age [1st degree] | -0.12 | 1.19 | -0.10 | 0.921 | 0.90 | 0.80 | 1.13 | 0.260 |
| δ age [2nd degree] | -0.93 | 2.24 | -0.42 | 0.677 | -1.64 | 2.21 | -0.74 | 0.459 |
| δ age [3rd degree] | -1.52 | 1.42 | -1.07 | 0.285 | -0.90 | 1.14 | -0.79 | 0.428 |
| Colony size [Medium-large] × δ age [1st degree] | 0.38 | 1.63 | 0.23 | 0.818 | 2.72 | 1.74 | 1.56 | 0.118 |
| Colony size [Very large] × δ age [1st degree] | 1.73 | 2.00 | 0.86 | 0.389 | -1.12 | 2.08 | -0.54 | 0.591 |
| Colony size [Medium-large] × δ age [2nd degree] | -2.30 | 3.69 | -0.62 | 0.533 | **15.04** | **8.60** | **1.75** | **0.080** |
| Colony size [Very large] × δ age [2nd degree] | -8.44 | 9.16 | -0.92 | 0.357 | -1.64 | 10.01 | -0.16 | 0.870 |
| Colony size [Medium-large] × δ age [3rd degree] | -2.44 | 3.15 | -0.78 | 0.438 | 6.38 | 3.95 | 1.62 | 0.106 |
| Colony size [Very large] × δ age [3rd degree] | -10.17 | 7.01 | -1.45 | 0.147 | 0.63 | 3.16 | 0.20 | 0.842 |
| **Random Effects** | | | | | | | |  |
| σ^2^ | 0.42 | | | 0.33 | | | | |
| τ_00_ | 0.00 _indID_ | | | 0.00 _indID_ | | | | |
|  | 0.25 _year_ | | | 0.14 _year_ | | | | |
|  | 0.30 _colonyID_ | | | 0.09 _colonyID_ | | | | |
| ICC | 0.57 | | | 0.41 | | | | |
| N | 160 _indID_ | | | 186 _indID_ | | | | |
|  | 15 _year_ | | | 15 _year_ | | | | |
|  | 25 _colonyID_ | | | 28 _colonyID_ | | | | |
| Observations | 213 | | | 272 | | | | |
| Marginal R^2^ / Conditional R^2^ | 0.215 / 0.661 | | | 0.373 / 0.631 | | | | |
